# On some unusual observations on pupal parasitoids of *Coccinella septempunctata* L. and *Harmonia axyridis* (PALLAS) (Coleoptera: Coccinellidae) during a summer heatwave

**DOI:** 10.64898/2026.12.28.777115

**Authors:** Holger Triltsch

## Abstract

Germany experienced an intense heatwave during the second half of June 2026. The heatwave broke monthly and all-time temperature records across several European countries. This remarkable meteorological event coincided with a field investigation into pupal parasitisation in ladybirds. Pupae of two ladybird species, *Coccinella septempunctata* and *Harmonia axyridis,* were collected at two different sites in Werder (Havel). For *Harmonia axyridis*, the pupation period came to a relatively quick end in late June. Pupae of this ladybird species were only parasitised by scuttle flies (*Phalacrotophora* spec.). *Coccinella septempunctata* pupae appeared later, which coincided exactly with the dramatic rise in temperature. The pupae, and consequently the emerging adults of *Coccinella septempunctata*, were very small in body size. Parasitisation by phorid flies of the genus *Phalacrotophora* did not occur at the elevated temperatures. In contrast, the eulophid wasp *Oomyzus scaposus* occurred more frequently as a pupal parasitoid of *Coccinella septempunctata*.

Naturally, the author of this study is well aware that the presented results are based on relatively limited data and therefore only offer an initial glimpse into the consequences of a heatwave under field conditions. Although a number of other factors alongside the exceptionally high temperatures can significantly influence parasitism, there were indications suggesting that scuttle flies and parasitic wasps such as *Oomyzus scaposus* respond differently to extreme heat. These initial findings seemed worth mentioning since to our knowledge no corresponding data exist in the literature to date.

## 1 Introduction

Over the past 30 years, the community of predatory coccinellids and their parasitic antagonists have experienced some considerable changes driven by the introduction of non-native species and global warming in central Europe.

Between 1995 and 2002 the spread of the multicoloured Asian ladybeetle *Harmonia axyridis* with its relatively broad dietary spectrum, resulted in the colonization of numerous habitats in Europe (BROWN, 2023; BROWN *et al.,* 2007). The extremely rapid spread and establishment of *Harmonia axyridis* has resulted in this species becoming more abundant in certain habitats than native species. The main mechanisms of negative impacts on native ladybirds mentioned by BROWN (2023) are competition for food, intraguild predation, disruption of the aphid natural enemy guild and disease transmission. Another serious challenge for native ladybirds is global warming and the increase in extreme weather events, such as heatwaves. CECCHETTO, BAUDINO & KNAPP (2026) argued that, unlike gradual and predictable long-term warming, short-term heatwaves impose severe thermal stress on the ectothermic insects. Climate chamber experiments showed that these extreme events reduce survival and aphid consumption rates of ladybird adults. Clear differences emerged between ladybird species, with the impact depending not just on how high the temperatures rose, but also on how long the heatwave persisted and *Harmonia axyridis* proved to be considerably more sensitive to heat than *Coccinella septempunctata* (CECCHETTO *et al.,* 2026). Further studies also reported effects of intense heat during the preimaginal development of ladybirds. In laboratory experiments, ZHANG, CAO, WANG, ZHANG & LIU (2014) demonstrated that heat stress on eggs not only reduced hatching success but also impact the subsequent development of *Harmonia axyridis*. A prolonged larval development and lower survival rate were observed.

These major changes presented above have undoubtedly affected the ladybird’s parasitic antagonists as well. The invasive ladybird *Harmonia axyridis* proved to be a suitable host especially for scuttle flies (Phoridae) of the genus *Phalacrotophora* ENDERLEIN (HONEK, MARTINKOVA & CERYNGIER, 2019; ROMANOV & MATVAIKINA, 2022). CERYNGIER *et al*. (2018) compared the parasitism of *Harmonia axyridis* in its native range with that in newly invaded areas. They found lower parasitisation rates in the invaded areas for different parasites, supporting the enemy release hypothesis. But especially in parasitoids of the genus *Phalacrotophora* there was strong evidence of parasitoid acquisition (CERYNGIER *et al*., 2018).

There are few laboratory studies that have recently investigated the direct impact of heatwaves on ladybird parasitoids. In this regard, WANG, ZHAO, JIAO, LI, & FEI (2026) published new data for *Oomyzus scaposus* (THOMSON) parasitising the pupae of *Coccinella septempunctata*. Experimental heatwaves negatively affected the brood size and accelerated the developmental period of *Oomyzus scaposus*. Exposure to heatwaves also affected the sex ratio though it remained highly female-biased. Some other investigations concentrated on *Dinocampus coccinellae* (SCHRANK), an important imaginal parasite of ladybirds (BAUDINO, ŽABOVÁ, ŘEŘICHA & KNAPP, 2025). High temperatures significantly increased mortality of the parasite. Moreover, it resulted in the inability of *Dinocampus coccinellae* to complete development at 30°C.

Despite all previous studies, there is a lack of field data because heatwaves are unpredictable events and making it difficult to plan field investigations in advance. Just such a coincidence occurred during a routine survey on the occurrence of ladybird pupal parasitoids, prompting efforts to collect as much data as possible. MALINSKI, MOORE, & KINGSOLVER (2024) summarized studies of heat stress and host-parasitoid interactions. They found that more than 90% of the studies involve hosts organisms that are agricultural insect pests, mainly Lepidoptera and aphids. They further argued that only a handful of studies exist for field conditions and that the majority of the data based on laboratory investigations.

## 2 Material and Methods

Pupae of the two ladybird species *Coccinella septempunctata* and *Harmonia axyridis* were collected at two different sites in Werder (Havel) in June and July 2026 (Table 1). One site was located in the centre of the town (52°22’5N/12°55’4E), the other one at a distance of 3.8 km at the periphery of Werder (Havel) (52°21’5N/12°52’5E).

**Tab. 1.**
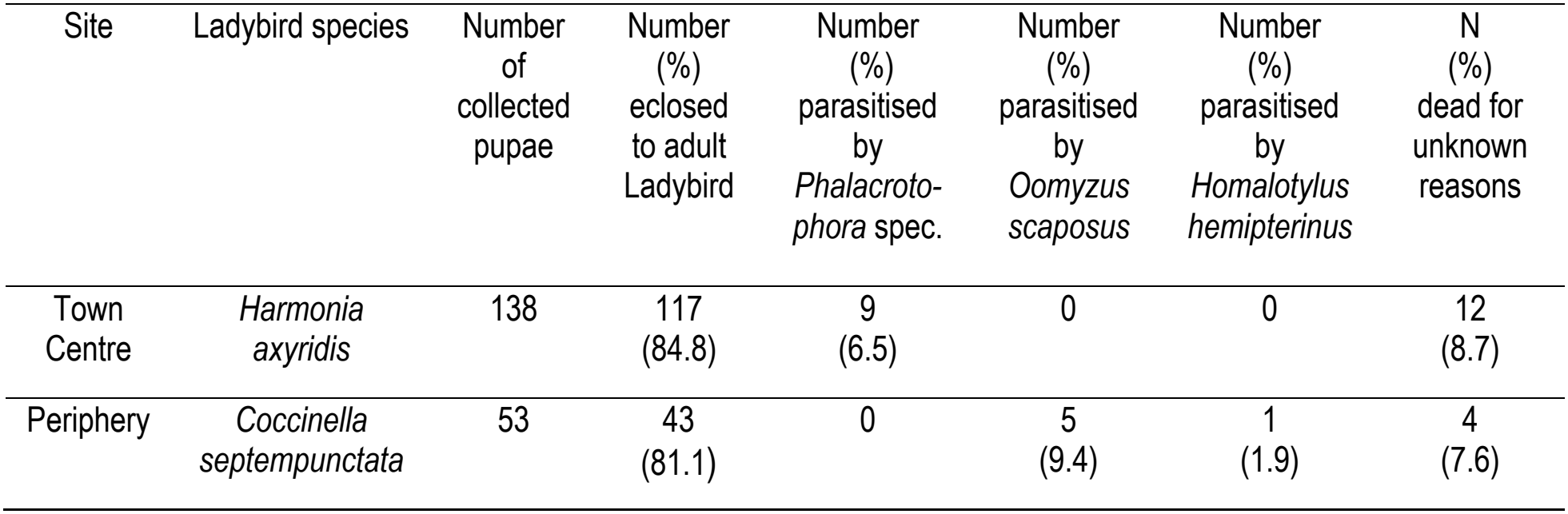
Number of collected, eclosed, parasitised and dead pupae of Harmonia axyridis and Coccinella septempunctata at Werder (Havel) 2026.

Both sites were examined for the presence of ladybird larvae and pupae starting from the end of May until no more ladybird pupae were found for seven consecutive days. All found pupae were transferred to the laboratory. Pupae were placed individually in small breeding container (25ml) for insects and all containers were checked two times a day and the emerging ladybirds and parasitoids were recorded. Unhatched pupae were considered to be dead after 25 days. Temperature in the laboratory was measured with a maximum-minimum-thermometer and outside temperature dates for Werder (Havel) were taken from an online database (ACCUWEATHER, 2026). Daily mean temperature was calculated as follows: ½ (daily maximum temperature + daily minimum temperature).

Parasitoids that emerged were preserved in 75% alcohol for further analysis and preservation. The parasitoids were examined using a stereomicroscope and all measurements were taken using a micrometre eyepiece. Species identification of scuttle flies (Phoridae) was carried out using the publications of DISNEY & BEUCK (1997), DURSKA, CERYNGIER & DISNEY (2003) and EBRAHIMI, KARIMI, MODARRES AWAL & FEKRAT (2014). The revised key of TIRUNAGARU, SAGADAI & KUMAR (2016) was used to identify *Homalotylus hemipterinus* (DESTEFANI), whereas Hymenopteran parasitoids of the genus *Oomyzus* RONDANI were identified based on the key of SONG, FEI, LI, ZHU & CAO (2020). All specimens are deposited in the collection of parasites, FB Biology and Chemistry, OSZ Werder (Havel).

The maximum length of all unhatched and parasitised ladybird pupae was determined as a measure for the body size and the pupae showing no signs of emergence were dissected to check for unhatched parasitoids.

## 3 Results

### 3.1 Climatic conditions

Germany, like other European countries, experienced an intense heatwave during the second half of June 2026. This heatwave followed a short period of lower temperatures across much of Europe. The described heatwave broke monthly and all-time temperature records across several European countries (ECMWF/Copernicus, 2026).

The temperature profile in Werder (Havel) for the investigated period is shown in Figure 1. Daily average temperatures remained below 20°C until June 17, making the first half of June relatively cool. From June 19 to July 2, average temperatures then exceeded 20°C, and two heatwaves occurred in short succession. In Werder (Havel) temperature peaked at June 19 with 33°C during daytime and at June 27 with 41°C during daytime and 24°C in the following night. According to SCHRÖTER *et al*. (2026) the second heat wave was without historical precedent in duration, extent and intensity. In Germany, there were new records of maximum temperature at 467 out of 488 measuring stations. In addition, these high temperatures lasted for an unusually long time: in Werder (Havel) the average daily maximum temperature over 7 days was 34.3°C and the average night temperature over 7 days was 18.4°C. Starting July 3, the average temperatures fell below 20°C once again.

**Fig. 1.**
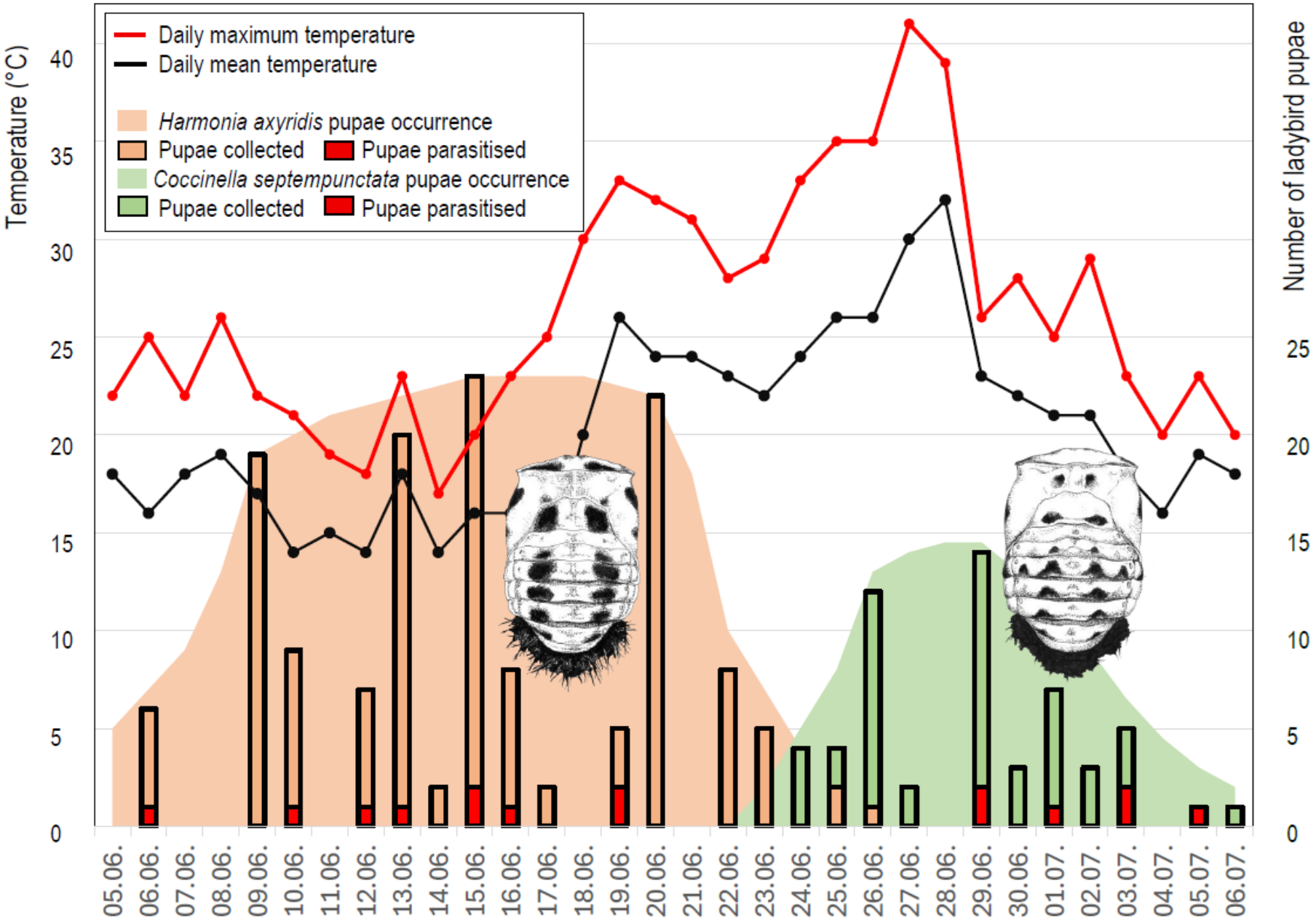
Temperature profile and occurrence of ladybird pupae and their parasitisation (temperature data according to ACCUWEATHER, 2026).

### 3.2 Ladybird pupae

During this study, 191 ladybird pupae were collected at two sites at Werder (Havel) (see Table 1). Pupae of *Harmonia axyridis* were found only at one site (“Town centre”), whereas *Coccinella septempunctata* pupae were only present at the other site (“Periphery”).

The investigated site “Town Centre” consists of shrubs and trees by the side of roads that border gardens. Most *Harmonia axyridis* pupae were found on heavily aphid infested Sweet Mock-Orange (*Philadelphus coronarius* L.) and some others on European Crap Apple (*Malus sylvestris* (L.) MILL.). *Harmonia axyridis* was the dominant ladybird species, only very few pupae of *Adalia bipunctata* (L.) were also observed. First pupae of *Harmonia axyridis* were found on June 6 and the period of pupae occurrence lasted 20 days. The decline in the occurrence of *Harmonia axyridis* pupae coincided with the sudden rise in temperature because of the second heatwave on June 22 (see Figure 1). In contrast at site “Periphery”, the first ladybird pupae of *Coccinella septempunctata* appeared 18 days later, which coincided exactly with the sharp rise in temperature. This site was a fallow land covered with Oats (*Avena sativa* L.), White Goosefoot (*Chenopodium album* L.), Common Tansy (*Tanacetum vulgare* L.), Common Mugwort (*Artemisia vulgaris* L.), Mayweed (*Anthemis arvensis* L.) and Common Vetch (*Vicia sativa* L.). Due to hot and dry weather conditions in the second half of May and few rain in June the oats were almost ripe and cereal aphids were relatively rare. *Coccinella septempunctata* was the dominant ladybird species, a few pupae of *Propylea quatuordecimpunctata* (L.) and *Coccinula quatuordecimpustulata* (L.) were additionally found. Pupae of *Coccinella septempunctata* were found for a duration of only 13 days and in relative low numbers (Figure 1).

A significant difference in ladybird pupal size was detectable. The pupae of *Harmonia axyridis* were significantly larger than the pupae of *Coccinella septempunctata* (P ≤0.001). In addition, the pupae of *Coccinella septempunctata* were also very small compared to the size specifications found in the literature. In contrast, the size of the *Harmonia axyridis* pupae corresponded to the data reported in the literature for adults of this species (POORANI, 2023) (Figure 2).

**Fig. 2.**
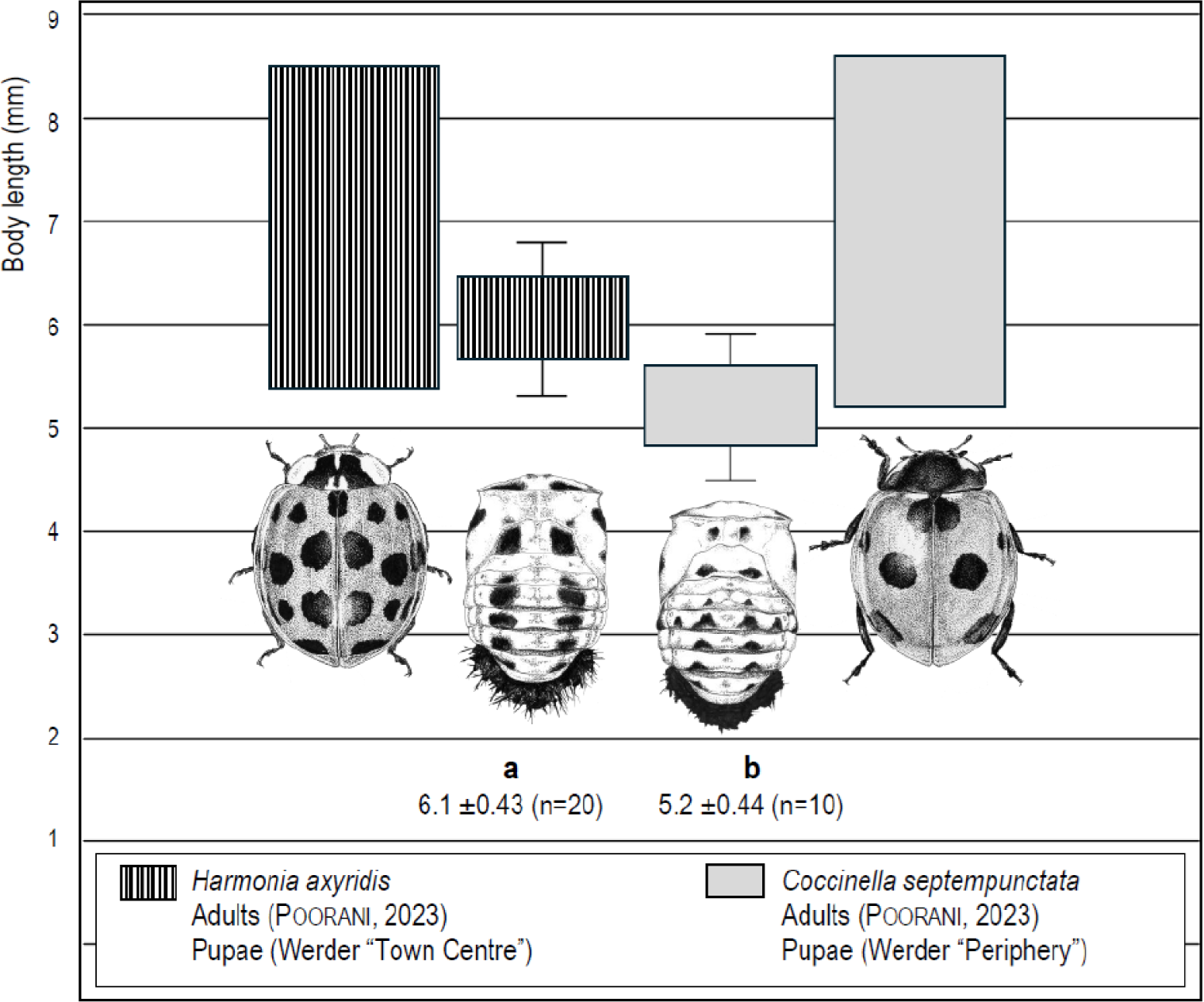
Size of parasitised and unhatched pupae of *Harmonia axyridis* and *Coccinella septempunctata* compared with data reported in the literature for adults.

Since it is conceivable that parasitoids prefer larger pupae, the size of parasitised ladybird pupae was also compared to that of dead pupae. No significant difference was found for either ladybird species. Parasitised pupae of *Harmonia axyridis* measured 6.1 ± 0.40 mm and dead pupae were 6.0 ± 0.44 mm long (P = 0.270). In *Coccinella septempunctata*, the parasitised pupae (5.2 ± 0.39 mm) were the same length as the dead pupae (5.2 ± 0.50 mm).

### 3.3 Pupal parasitoids

#### a. Scuttle flies (Phoridae)

At Werder (Havel) *Phalacrotophora fasciata* (FALLEN) and *Phalacrotophora berolinensis* SCHMITZ were the only confirmed pupal parasitoids of *Harmonia axyridis.* The overall percentage of parasitism was 6.5%, as fly larvae successfully emerged from 9 out of 138 collected pupae (Table 1).

Almost all phorid larvae ruptured the ladybird pupa ventrally beneath the head, between the leg cases, to emerge from the pupa (Figure 4a). Only one ladybird pupa was opened ventrally below the lower edge of the elytra.

Considering the data from DISNEY, MAJERUS & WALPOLE (1994), some population parameters of *Phalacrotophora* could be derived (see Figure 3). DISNEY *et al*. (1994) state a duration of 7 to 12 days for the egg-larval development. Consequently, the flies likely attacked the ladybird pupae in the period from May 25 to June 17. During these three weeks, the average daily temperature ranged between 13 and 20°C, and the number of *Harmonia axyridis* pupae increased. The peak of fly activity was therefore the period from June 3 to 10. During the subsequent heatwave and the decline of the ladybird pupae, there was no longer any phorid fly activity.

**Fig. 3.**
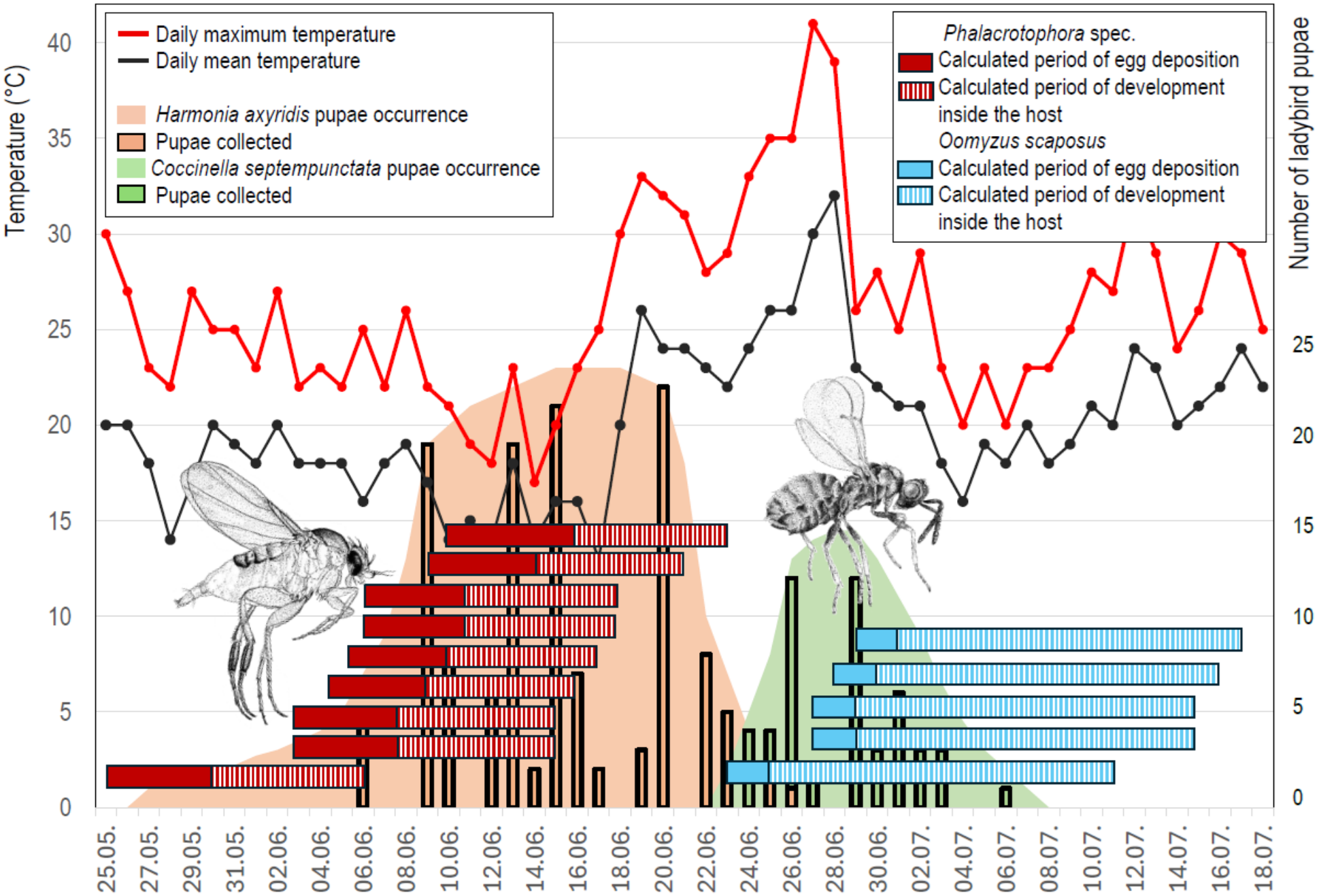
Calculated flight activity of *Phalacrotophora* spec. and *Oomyzus scaposus* (period of development inside the host for *Phalacrotophora* spec. according to DISNEY *et al.,* 1994 and for *Oomyzus scaposus* according to WANG *et al.,* 2026; temperature data according to ACCUWEATHER, 2026).

A total of 23 *Phalacrotophora* larvae emerged, meaning an average of 2.6 larvae hatched per ladybird pupa. The number of emerged phorid larvae could not be correlated significantly (R = −0.2282) with the size of the ladybird pupa. The maximum number of parasitoid larvae per pupa was 5. Interestingly, the number of emerging larvae per ladybird pupa consistently declined over time. 30.4% of the hatched scuttle fly larvae successfully emerged as adult flies, comprising three males and two females of *Phalacrotophora fasciata* and two males of *Phalacrotophora berolinensis*.

In this study *Phalacrotophora fasciata* was the most frequently observed parasitoid of *Harmonia axyridis* pupae and pupal development lasted between 15 and 18 days, averaging 16.8 days at 22.3°C. No significant correlation (R = −0.1822) with temperature was found.

#### b. Parasitoid wasps (Encyrtidae and Eulophidae)

Pupae of *Coccinella septempunctata* were not parasitised by phorids at all; instead, two hymenopteran parasitoids, *Oomyzus scaposus* and *Homalotylus hemipterinus*, were detectetd. The overall parasitisation rate was 11,3% (Table 1).

Only one of the 53 collected *Coccinella septempunctata* pupae (1.9%) yielded Encyrtidae belonging to the species *Homalotylus hemipterinus* (Table 1). Four females hatched on July 11 from the ladybird pupae that was found on June 29. Following the emergence of the encyrtid parasitoids, the 6.1 mm long and black-discoloured ladybird pupae exhibited four rounded exit holes, this means that each wasp used its own hole to emerge. One was located in the pronotum, the other three in the tergites (see Figure 4c).

**Fig. 4.**
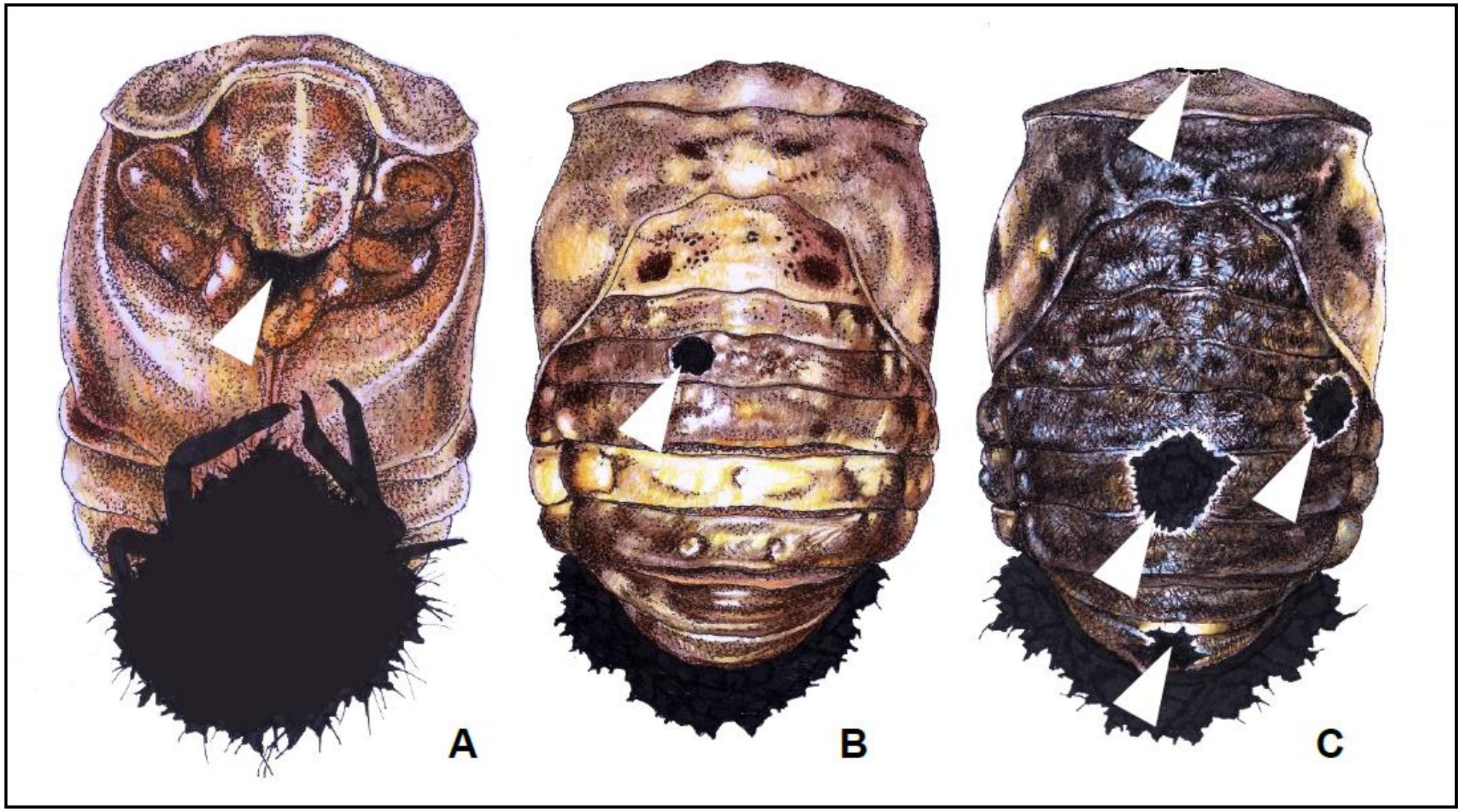
Parasitised ladybird pupae at Werder (Havel) 2026 after parasitoid emergence (exit holes indicated by white triangels). A Pupa of *Harmonia axyridis* after parasitisation with *Phalacrotophora* spec. B Pupa of *Cocinella septempunctata* after parasitisation with *Oomyzus scaposus* C Pupa of *C. septempunctata* after parasitisation with *Homalotylus hemipterinus*

With a parasitisation rate of 9.4%, *Oomyzus scaposus* was the most common pupal parasitoid of *Coccinella septempunctata*. Out of five host pupae, a total of 29 wasps emerged, of which 26 were females and only three were males. This represented a sex ratio of 8.7:1. Adults of both sexes – six females and three males – emerged from only a single ladybird pupa. This also happened to be the pupa with the highest number of parasitoids. An average of 5.8 parasitoids emerged per ladybird pupa between July 11 and 17. Following the emergence of the eulophid parasitoids, the ladybird pupae exhibited one or two rounded exit holes, mostly located in the tergites (see Figure 4b), in one case in the pronotum. The exit holes of *Oomyzus scaposus* were always perfectly circular and distinctly smaller than those of *Homalotylus hemipterinus*. No correlation (R= −0.2051) could be found between host pupal size and the number of parasitoids.

Based on data of WANG *et al*. (2026) on the preimaginal development of *Oomyzus scaposus*, the period of flight activity of the parasitoid was calculated. The authors specify a complete development time from oviposition to adult eclosion of 16 to 18 days. Unlike the dipterans *Phalacrotophora*, the parasitoid wasps were mostly active at the time when ladybird pupae were most abundant. This was the case right during the heatwave with average daily temperatures above 25°C (see Figure 3).

## 4. Discussion

At the beginning of this chapter, a few brief remarks should be made regarding the identification of the recorded parasitoids, as there have been some confusion and taxanomic revisions in the past. In phorid flies, females of *Phalacrotophora berolinensis* can be readily identified by the dark, thorn-like structure at the postero-lateral border of the abdominal segment and the pale slim metatarsus (DISNEY & BEUK, 1997). Unlike *Phalacrotophora berolinensis*, the females of *Phalacrotophora fasciata* have dark, somewhat swollen metatarsi. In male *Phalacrotophora fasciata* the right lobe of hypandrium is clearly longer than the left lobe (DISNEY & BEUK, 1997). DURSKA, CERYNGIER & DISNEY (2003) highlighted the difficulties in identifying *Phalacrotophora* males and introduced a new diagnostic character to facilitate identification. In contrast to the other species, the left lobe of the hypandrium is covered with dense microsetae in *Phalacrotophora berolinensis*. In the past, another issue arose regarding the identification of individual *Homalotylus* species. CERYNGIER *et al*. (2018) pointed out the erroneous identification of *Homalotylus flaminius* (DALMAN), as this species only parasitise ladybird species of the tribe Scymnini. TRJAPITZIN (2013) notes that, following a re-examination of the holotype by NOYES (2010), *Homalotylus eytelweinii* (RATZEBURG) shows similarities to the species description of *Homalotylus hemipterinus*. The latter species is a well-known parasitoid of several members of the tribe Coccinellini. The present study follows the view of NOYES (2010) and TRJAPITZIN (2013) and takes into account the revised key by TIRUNAGARU *et al*. (2016).

To demonstrate the actual effects of a heatwave on ladybird-parasitoid interactions in the field, it is necessary to compare the data with existing studies conducted under non-heatwave conditions. Such studies are not particularly numerous; the most important ones come from the Czech Republic (HONEK *et al.,* 2019), Germany (TRILTSCH, 1996), Italy (FRANCATI, 2015), Poland (DURSKA & CERYNGIER, 2014), the United Kingdom (COMONT *et al*., 2014) and the Ukraine and Russia (ROMANOV & MATVEIKINA, 2022) (Table 2). Most of them focused on parasitoid acquisition regarding the invasive ladybird *Harmonia axyridis*, and exact dates for when the pupae were collected are missing. Consequently, it is not possible to assign exact weather data. A study closely comparable to the current study was conducted by HONEK *et al*. (2019). However, by contrast, the ladybird pupae of *Coccinella septempunctata* and *Harmonia axyridis* were collected within the same habitat in order to identify differences in their preference as hosts for parasitoids. HONEK and his colleagues found large numbers of pupae of both ladybird species between June 4 and 25 near Prague in a pea field and a ruderal patch with nettles. During this period, the daily mean temperatures averaged 17.8°C (11.0-21.9°C) and the absolute maximum temperature reached 29.1°C (METEOSTAT, 2026). At both sites investigated, pupation and adult eclosion occurred earlier in *Coccinella septempunctata* than in *Harmonia axyridis*. An explanation for this could be the different aphid densities required by the two ladybird species for their development. *Coccinella septempunctata* is a typical species in open landscapes with lower vegetation, and a few aphids are often sufficient for the ladybirds to colonize the field. The preferred habitat of *Harmonia axyridis* are shrubs and trees, suggesting that this species prefers higher aphid densities for this reason (HONEK *et al.,* 2019).

**Tab. 2.** Number of collected and parasitised pupae of Harmonia axyridis according to studies in Europe.

| Year | Region | Habitat | Number of collected pupae | Percentage (%) pupae eclosed to adults | Percentage (%) parasitised by *Phalacroto-phora* spec. | Percentage (%) parasitised by *Oomyzus scaposus* | References |
|---|---|---|---|---|---|---|---|
| 2008-2011 | various locations across England (United Kingdom) | not specified | 4111 | 98.3 | 1.7 | 0.03 | COMONT *et al.* (2014) |
| 2008-2012 | Warsaw (Poland) | shrubs and trees | 1054 | 93.0 | 5.3 | 0.00 | DURSKA & CERYNGIER (2014) |
| 2013 | Bologna (Italy) | different trees | 98 | not specified | 5.1 | 0.00 | FRANCATI (2015) |
| 2014 | Bologna (Italy) | different trees | 125 | not specified | 0.8 | 0.00 | FRANCATI (2015) |
| 2018 | Prague (Czech Republic) | nettles | 310 | 91.9 | 2.9 | 0.00 | HONEK *et al.* (2019) |
| 2018 | Prague (Czech Republic) | peas | 426 | 94.8 | 0.4 | 0.00 | HONEK *et al.* (2019) |
| 2020 | Moscow (Russia) | shrubs and trees | 172 | not specified | 1.8 | 0.00 | ROMANOV & MATVEIKINA (2022) |
| 2020 | Yalta (Ukraine) | shrubs and trees | 90 | not specified | 12.2 | 0.00 | ROMANOV & MATVEIKINA (2022) |
| 2026 | Werder (Havel) (Germany) | shrubs and trees | 138 | 84.8 | 6.5 | 0.00 | present study |

In Werder (Havel), it was not possible to collect pupae of both ladybird species in the same habitat. Only at the beginning of May, well before the appearance of larvae and pupae, *Coccinella septempunctata* and *Harmonia axyridis* adults could be found simultaneously at site “Periphery”. Thus, in this study, the pupae were found at separate sites, each corresponding to the preferred habitat of the respective species. Furthermore, the pupation of *Harmonia axyridis* took place significantly earlier and under different temperature conditions than that of *Coccinella septempunctata*. During the pupation period of *Harmonia axyridis*, the mean daily temperature was 19.3°C (13.0-26.0°C), with a maximum recorded temperature of 35.0°C. This period lasted for three weeks. In *Coccinella septempunctata*, the pupation period was one week shorter, with an average daily temperature of 22.8°C (16.0-32.0°C) and an absolute maximum of 41.0°C (see Figure 1).

As the pupation period of *Harmonia axyridis* began during the first half of June, the pupal development was only affected toward the end by a weaker heatwave from June 17 onward. Consequently, the observed data regarding pupation and parasitism align closely with findings other investigations conducted within Europe (Table 2). In almost all investigations, phorids of the genus *Phalacrotophora* were the only pupal parasitoids of *Harmonia axyridis*. Another parasitoid, *Oomyzus scaposus*, was detected in only a single study in the United Kingdom. In this case, however, only a single pupa among 4111 collectetd pupae was affected (COMONT *et al.,*2014). Among the phorids, *Phalacrotophora fasciata* was the most frequent species identified in nearly all studies (COMONT *et al*., 2014, FRANCATI, 2015, HONEK *et al.,* 2019) (Table 2). In some cases, the presence of *Phalacrotophora berolinensis* as a second species could be confirmed (COMONT *et al*., 2014, ROMANOV & MATVEIKINA, 2022). According to CERYNGIER *et al*. (2018), four species of the genus *Phalacrotophora* have been recorded in Europe as parasitoids of *Harmonia axyridis* pupae, *Phalacrotophora fasciata, Ph. berolinensis, Ph. beuki* DISNEY and *Ph. delageae* DISNEY. Looking at the overall data collected so far, however, it can be stated that *Phalacrotophora fasciata*, is the most significant pupal parasitoid of *Harmina axyridis* in Europe. The present study now confirms these findings for Germany as well. The first record of *Phalacrotophora berolinensis* on pupae of *Harmonia axyridis* in Germany was rather surprising, because this species is relatively rare here, Malaise traps have so far only yielded individual specimens of this species (GRUNDMANN, 2023). At 2.6 (1-5), the number of phorid larvae that emerged from a single *Harmonia axyridis* pupa was relatively low. ROMANOV & MATVEIKINA (2022) report three larvae per pupa, while HONEK *et al*. (2019) give values of 3.9 and 7.2 larvae per pupa for *Coccinella septempunctata*.

In evaluating the data here presented, it was found that the frequency of *Phalacrotophora* emergence had a temporal trend. A remarkably higher number of parasitised pupae was found during the first half of ladybird pupae occurrence. Interestingly, a relationship with temperature is also evident here, given that daily average temperature remained below 20°C during the first half, while they were considerably higher in the second half (Figure 3). This relationship becomes even clearer when considering the calculated period of flight activity in *Phalacrotophora*. Precisely with the sudden surge in temperature caused by the first heatwave, the phorids ceased to be active.

The total percentage of *Harmonia axyridis* pupae eclosed to adults was somewhat lower than in similar studies by COMONT *et al.,* 2014, and HONEK *et al.,* 2019. A possible reason for this may have been the relatively high daily mean temperatures of 24.1°C (22.0-26.0°C) in the laboratory from June 18 to 28. CECCHETTO *et al*. (2026) found that during simulated heatwaves, *Harmonia axyridis* is particularly sensitive to them and the mortality rate increases rapidly. The dead ladybird pupae were dissected, but no further parasitoids were found. Only one pupa had probably been collected already empty, with the exit hole indicating parasitisation by *Phalacrotophora*.

As already mentioned above, the pupation of *Coccinella septempunctata* took place under completely different conditions, coinciding with an exceptional heatwave. It is precisely during this period that unusual results concerning the parasitisation of ladybird pupae have been observed, deviating markedly from previous studies (Table 3). However, before discussing the pupal parasitoids in detail, a few remarks should first be made regarding their hosts, the pupae of *Coccinella septempunctata*. Even during the study, it was noticeable that the emerged adults of *Coccinella septempunctata* were considerably smaller than those of *Harmonia axyridis.* Therefore, it was decided to determine the size of the remaining pupae – that is the parasitised and unhatched pupae – in order to obtain indications of the size ratios of the two ladybird species. The size of the ladybird pupa is a good indicator of the size of the emerging adult, because adults are of the same size or slightly larger than the pupa (JASROTIA, KALARAMNA, JAGLAN, MAANJU & KUMARI (2025). The body size of predatory ladybirds is a crucial factor that determines fitness and significantly influences reproduction rate, foraging, and survival (ZHOU, HONEK, POWELL, & CARTER (1995). Studies show that there can be significant differences in the body size of adult *Coccinella septempunctata* at different sampling sites, and that body size determines fat reserves and thus hibernation success (ZHOU *et al.,* 1995). However, the high variability in body size among predatory ladybirds is, of course, also an adaptation to fluctuations in food availability and adult body size is largely determined by temperature and the amount of food during larval development (Triltsch, 1997). In breeding experiments with different temperatures and relative food scarcity, the smallest adults of *Coccinella septempunctata* that hatched were 5.7 ±0.8 mm long, which is still larger than the majority of the pupae found in Werder (Havel) during this investigation. These smallest adults mentioned above were provided with 5 aphids (*Sitobion avenae* [FABR.]) during their larval development at a daily average temperature of 20°C and consumed a total of 161 aphids. At a daily average temperature of 25°C, this daily amount was not sufficient for survival, and the larvae died after 15.0 ±3.51 days if they did not receive at least 10 aphids per day to feed on (TRILTSCH, 1997). Considering that in the two weeks before the increased appearance of *Coccinella septempunctata* pupae, average temperatures of 23.0°C (13.0-32.0°C) and average daily highs of 31.0°C (20.0-41.0°C) prevailed, one can assess how difficult it became for the ladybird larvae due to the heatwave to find a sufficient amount of food with relatively low aphid occurrence in the field.

**Tab. 3.** Number of collected and parasitised pupae of Coccinella septempunctata and corresponding temperature data according to studies in central Europe (temperature data 1994 and 2018 according to METEOSTAT, 2026 and for 2026 according to ACCUWEATHER, 2026).

| Year<br>(period of pupa collection) | Region | Habitat | Average daily maximum tempe-rature<br>(°C) | Absolute maximum tempe-rature<br>(°C) | Number of collected pupae<br>(Percentage eclosed to adults<br>%) | Percentage (%) parasitised by *Phalacroto-phora* spec. | Percentage (%) parasitised by *Oomyzus scaposus* | Refe-rences |
|---|---|---|---|---|---|---|---|---|
| 1994<br>(June 23 - July 07) | Magde-burg Boerde | meadow, oats | 27.3 | 34.1 | 61<br>(91.8) | 4.9 | 0.0 | TRILTSCH (1995) |
| 1994<br>(June 28 - July 11) | Northern Flaeming | spring wheat | 26.3 | 33.8 | 114<br>(77.2) | 20.2 | 0.9 | TRILTSCH (1995) |
| 1994<br>(July 03 - July 10) | Berlin-Staaken | oats | 25.2 | 32.1 | 72<br>(76.4) | 15.9 | 1.4 | TRILTSCH (1995) |
| 2018<br>(June 04 - June 15) | Prague | nettles | 23.8 | 29.1 | 375<br>(47.5) | 39.3 | 2.7 | HONEK *et al.* (2019) |
| 2018<br>(June 14 - June 25) | Prague | peas | 21.4 | 29.0 | 867<br>(78.9) | 10.7 | 0.3 | HONEK *et al.* (2019) |
| 2026<br>(June 24 - July 06) | Werder (Havel) | fallow land | 29.0 | 41.0 | 53<br>(81.1) | 0.0 | 9.4 | present study |

Besides the noticeably small body size of *Coccinella*, the absence of *Phalacrotophora* spec. as a parasitoid represented the second notable finding of this field study.

The total absence may suggest that these phorid parasitoids could be sensitive to extreme heat. It is unlikely that *Phalacrotophora* was not present in this habitat, as these phorids have consistently occurred in open field vegetations in other studies, even at lower ladybird pupal densities (Table 3). *Phalacrotophora* targets mature ladybird larvae or prepupae for oviposition (HURST, McMEECHAN & MAJERUS 1998) and *Oomyzus scaposus* preferentially attacks older larvae (FEI, GOLS & HARVEY, 2023), meaning their flight activity should overlap temporally within a specific habitat. This was evidently not the case in the present field study. Adult *Phalacrotophora* were particularly active from June 17 to 25 at Werder “Town Centre” when average daily temperatures reached 17.1°C with maximum daily temperatures of 23.2°C. When adult *Oomyzus scaposus* were flight-active during the period from June 23 to July 1 at Werder “Periphery”, daily average temperatures still reached 25.1°C, with average maximum temperatures of 32.3°C.

Data on pupal parasitisation and temperature shown in Table 3 were analyzed for correlations. For these calculations, historical weather data from the database METEOSTAT (2026) had to be used in some cases, selecting the available weather station located closest to the specified study area. Correlations of parasitisation rates of *Phalacrotophora* spec. with temperature revealed negative relationships for the average daily maximum (R = −0.4863) and for the absolute maximum value (R= −0.6699). Remarkably, however, the same correlations were positive for *Oomyzus scaposus*, with R= 0.5779 for the average daily maximum temperature and R= 0.7710 for the absolute maximum temperature. However, additional field research with exact temperature data is necessary to confirm these correlations. It would be highly beneficial if future field studies on the ladybird-parasitoid-interaction also recorded the exact climatic conditions and included them in the analysis.

Thus, it is possible that phorid parasitoids and parasitic wasps like *Oomyzus scaposus* differ significantly with regard to their susceptibility to heatwaves. Both pupal parasitoids spend their larval development inside the ladybird pupa. However, these pupae are preferably located on the upper and outer parts of the plant, i.e., in sun-exposed locations (OHASHI, SAKURATANI, OSAWA, YANO & TAKAFUJI, 2005). During extreme heat, this otherwise highly advantageous “refuge” can now turn into a lethal “prison”. After only 7 to 12 days, the adult phorid larvae leave the host pupa to pupate in the soil. However, the larvae of *Oomyzus scaposus* do not leave the host pupa and pupate within it. This results in a significantly longer time span within the sun-exposed ladybird pupa - 16 to 18 days - and thus a greater risk of a heated habitation. This could be the reason for a higher heat tolerance of *Oomyzus scaposus*. In a recent laboratory investigation WANG *et al*. (2026) found, that all pupae of *Coccinella septempunctata* parasitised by *Oomyzus* spec. died at high daily temperatures of 28-32°C. In subsequent experiments, they kept the parasitised ladybird pupae at 22/20°C (day-night temperature) and exposed them to a heatwave of 33°C for up to 3 hours daily. Under these conditions, mortality was not increased, ranging from 20 to 37 %. However, the brood size decreased from 12 to 10 wasps per host pupa, and the developmental time from egg to adult accelerate from 17 to 16 days (WANG *et al.,* 2026).

Considering that the pupae of *Coccinella septempunctata* in Werder (Havel) were exposed to temperatures above 30°C for 40 hours and above 33°C for 24 hours in June (DWD CLIMATE DATA CENTER, 2026), the relatively high parasitisation rate of 9.4% is all the more remarkable. At 5.8 wasps per host pupa, however, the brood size was very small compared to the results of WANG *et al*. (2026).

Due to the absence of parasitism by *Phalacrotophora* spec., the overall hatching rate of *Coccinella septempunctata* adults was comparatively high at 81.1% (Table 3), despite the heatwave and the described food scarcity. The dead ladybird pupae were dissected, but no further parasitoids were found. One pupa was empty, one was dried out, and two pupae contained a dead adult ladybird.

In laboratory experiments, XIA, VAN DER WERF & RABBINGE (1999) found that *Coccinella septempunctata* has the highest survival from egg to adult at 25°C. At 35°C, *Coccinella septempunctata* developed the fastest, but its mortality rate was twice as high. Daily maximum temperatures exceeding 30°C were at least measured in Werder (Havel) on five days during the pupation period of *Coccinella septempunctata*.

Naturally, the author of this study is well aware that the present results are based on relatively limited data and therefore only offer an initial glimpse into the consequences of a heatwave under field conditions. Although, a number of other factors alongside the exceptionally high temperatures can significantly influence parasitism the following observations could probably be attributed to the influence of extreme heat. For *Harmonia axyridis*, the pupation period came to a relatively quick end in late June. The pupae, and consequently the emerging adults of *Coccinella septempunctata*, were very small in body size. Parasitisation of ladybird pupae by phorid flies of the genus *Phalacrotophora* did not occur at the elevated temperatures. In contrast, the eulophid wasp *Oomyzus scaposus* occurred more frequently as a pupal parasitoid of *Coccinella septempunctata*.

## Acknowledgment

I would like to thank Ramona Schleußer for her dedicated care of the collected ladybird pupae in the laboratory and Andreas Prill for his support in collecting the ladybird pupae. I gratefully acknowledge the OSZ Werder (Havel) for providing microscopes, cameras and further technical equipment.

## Author contribution

The author is solely responsible for the conceptualization, methodology, analysis, and writing of the manuscript.

## Data availability statement

Data available on reasonable request from the author.

